# Effects of Proton Dose and Linear Energy Transfer on Human Peripheral Blood Lymphocyte Viability

**DOI:** 10.64898/2026.12.15.774216

**Authors:** Madison E. Grayson, Priti Gupta, Yuting Li, Henry Meyer, Fada Guan, Alan Lopez, Steven H. Lin, Radhe Mohan

**Affiliations:** Department of Radiation Physics, The University of Texas MD Anderson Cancer Center, Houston, Texas; Department of Radiation Oncology, The University of Texas MD Anderson Cancer Center, Houston, Texas; Cancer Neuroscience Program, The University of Texas MD Anderson Cancer Center, Houston, Texas

## Abstract

**Purpose:** Radiation induced lymphopenia (RIL) has been associated with adverse clinical outcomes in patients treated with radiation therapy. Although proton therapy has the potential to reduce RIL risk, the impact of proton linear energy transfer (LET) is not well characterized. This study investigated the impact of proton dose and LET on human peripheral blood lymphocytes.

**Methods:** Human peripheral blood mononuclear cells (PBMCs) were isolated from healthy donors and were irradiated using a specialized irradiation device that allowed for exposure to multiple combinations of proton dose (0.50 – 4.74 Gy) and LET (3.5 – 15.8 keV/µm). Lymphocyte viability and apoptosis were assessed using Annexin V and propidium iodide staining and flow cytometry after 24 and 48 hours following irradiation. Orthovoltage photon irradiation was performed with PBMCs from a separate healthy donor group. Paired comparisons and linear mixed effects models were used to evaluate the association between LET and lymphocyte viability.

**Results:** Lymphocyte control-normalized viability decreased with increasing dose, with greater reductions in viability after 48 hours. Comparisons between the lower and higher LET conditions at approximately matched doses showed mean reductions in viability of 2.1 (95% confidence interval (CI): 1.3-2.9) after 24 hours and 7.3 percentage points (95% CI: 6.2-8.5) after 48 hours. After accounting for dose, increasing LET was significantly associated with reduced viability after 24 hours (p < 0.001) and 48 hours (p < 0.001).

**Conclusions:** Increasing proton LET was associated with reduced lymphocyte control-normalized viability after accounting for dose. The findings highlight the potential significance of the consideration of LET when evaluating the biological effect of protons on lymphocytes. It also provides a foundation for the incorporation of LET-dependent lymphocyte responses into future RIL risk prediction models and lymphocyte sparing treatment optimization approaches.

## Introduction

Radiation induced lymphopenia (RIL) is a common adverse effect of radiation therapy (RT) and has been observed in patients with several types of solid tumors^1–8^. Severe RIL (grades 3 and 4) has been shown to have a significant detrimental association with overall survival and poorer treatment outcomes^3,7–10^. Lower pretreatment absolute lymphocyte counts (ALCs) have been associated with reduced responses to PD-1 inhibitor therapy^11^. Furthermore, severe lymphopenia following chemoradiation may exacerbate this effect, as RIL has been associated with diminished benefit from subsequent immunotherapy^12^. Therefore, understanding the underlying mechanisms of RIL is essential for developing strategies to mitigate its adverse effects and improve the efficacy of immunotherapy.

Lymphocytes are considered highly radiosensitive and have been shown to undergo apoptosis after exposure to relatively low radiation doses^13^. During RT, circulating lymphocytes are exposed to radiation as they circulate through the treatment field, including highly perfused organs such as the heart and lungs, or while residing in lymphoid organs in the treatment field such as the spleen and lymph nodes. Irradiation of circulating lymphocytes and lymphoid organs may contribute to the development of RIL, especially over the course of fractionated treatment^2,13–15^. Due to its characteristic highly conformal dose distributions, proton therapy has the potential to reduce this exposure. Previous studies have demonstrated such potential for proton therapy to reduce severe RIL compared with photon therapy in patients with glioblastoma and esophageal cancer^10,16–18^. Studies have investigated how differing dose distributions between treatment modalities can influence predicted RIL risk^19^. More recently, Hu et al. demonstrated that a deep-learning model of RIL risk can be incorporated into the treatment plan optimization process to produce plans that reduce predicted risk in patients with esophageal cancer^20^.

The biological effectiveness of proton irradiation can vary significantly with linear energy transfer (LET). Protons deposit energy more densely as they slow down, resulting in proton LET increasing as a function of depth along the beam direction. Studies have shown that proton relative biological effectiveness (RBE) depends on physical dose, LET, and biological endpoint^21,22^. However, clinical proton treatment planning typically assumes a constant RBE of 1.1. Therefore, the biological effects of increased LET in normal tissues may not be fully accounted for in conventional treatment planning. If lymphocytes are more sensitive to higher LET protons, their biological response may not be adequately represented in current standard of care treatment plans or in RIL risk modeling.

Previous studies have reported the impact of proton irradiation on human peripheral blood lymphocytes. Miszczyk et al. compared lymphocyte responses to proton and photon irradiation and showed that both modalities induce cell death through apoptosis and necrosis^23^. In another study, Miszczyk at al. showed a dose-dependent increase in apoptosis following proton irradiation and identified caspase-3 activation as a potential mechanism of proton-induced apoptosis^24^. Recently, Balakin et al. also investigated the impact of proton LET on micronuclei induction in human peripheral blood lymphocytes at LET values of approximately 0.7 and 2.5 keV/µm^25^. Between 1 to 2 Gy, they observed increased micronuclei production following higher LET proton irradiation. Although these studies provide insight into the biological response of lymphocytes to proton irradiation, relatively little is understood about the impact of proton LET on lymphocyte viability. Most experimental studies used to develop proton RBE models evaluated clonogenic survival of proliferating cell lines^22^. Additional experimental data is needed to better understand how proton dose and LET influence lymphocyte viability.

In this study, we investigated the sensitivity of human peripheral blood lymphocyte viability and apoptosis to proton dose and LET of monoenergetic scanning beam incident on a specialized multi-step irradiation device (the “jig”). This system allowed us to expose lymphocytes simultaneously to multiple combinations of proton dose and dose-averaged LET (termed LET_D_) over the spread of proton energies caused by their transport to irradiated cells. Cell viability was evaluated after 24 and 48 hours following irradiation using flow cytometry. We hypothesized that increasing proton LET would be associated with reduced lymphocyte viability after accounting for physical dose. The results of this study may improve our understanding of lymphocyte sensitivity to protons and provide a foundation for future work incorporating LET into RIL risk prediction models and proton treatment planning approaches for reducing RIL risk.

## Methods

### Proton irradiation device and dosimetric characterization

A specialized Lucite irradiation device (“jig”), based on the approach described by Guan et al. and Bronk et al., was used to expose human peripheral blood mononuclear cells (PBMCs) to different combinations of proton dose and LET_D_ during a single scanning proton beam delivery (Figure 1A)^26,27^. The jig slots into the snout of the proton treatment head similarly to a compensator and a 96-well plate is seated on top of the jig with the scanning beam incident on the bottom of the plate (Figure S1A). The jig has a series of stepped thicknesses that change the depth of the well plate relative to the distal edge of the depth-dose distribution, resulting in different combinations of dose and LET_D_ at each step (Figure 1B). Dose and LET were determined using Monte Carlo simulations based on the Geant4 toolkit.

**Figure 1.**
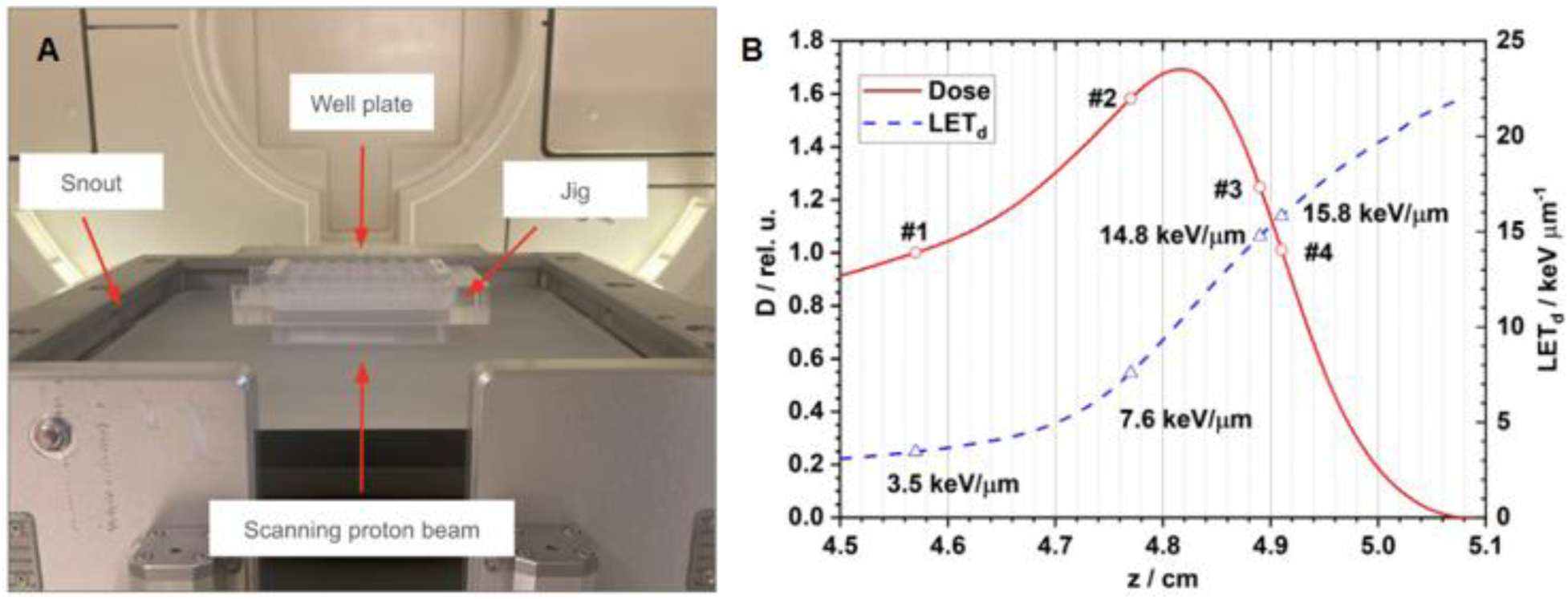
Proton irradiation device and dosimetric characterization. (A) Photograph of the specialized Lucite jig positioned within the proton treatment head with a well plate seated above and the scanning proton beam incident from below. (B) Dose and LET_D_ to steps #1 - 4 of the jig.

A scanning proton distribution with energy of 80.5 MeV and spot spacing of 1 cm was designed to produce a uniform field across the 12 cm x 8 cm jig. Individual spot weights were optimized using an in-house inverse planning script to achieve the desired uniformity. Absolute dose at each step was verified using an advanced Markus parallel-plate ionization chamber. Dose uniformity and position accuracy was qualitatively evaluated using Gafchromic EBT4 film (Figure S1B).

### Peripheral blood mononuclear cell (PBMC) collection and preparation

Peripheral blood samples were collected from healthy donors ranging in age from 24 to 40 years old on the morning of each experiment. The study was reviewed and approved by the Institutional Review Board (IRB) of the University of Texas MD Anderson Cancer Center (Protocol No. LAB09-0983). All procedures involving human participants were conducted in accordance with institutional ethical guidelines and applicable regulations. PBMCs were isolated by density-gradient centrifugation and used immediately following isolation. Freshly isolated PBMCs were seeded at approximately 1 × 10^5^ cells per well in flat-bottom 96-well culture plates, with three technical replicates for each irradiation condition.

Control samples were plated identically to the irradiated samples but were not exposed to radiation. Cells were irradiated after plating and cultured in RPMI medium supplemented with 10% fetal bovine serum (FBS). Following irradiation, cells were incubated at 37°C until flow cytometric analysis. All plates were maintained under identical experimental conditions throughout the study.

### Proton and photon irradiation procedures

Before irradiation, the well plates were centrifuged to concentrate the cells into a pellet at the bottom of each well. This ensures that the cells are positioned within the intended dose and LET_D_ region. The pellet integrity was verified using light microscopy. Immediately prior to irradiation, the culture medium was removed from each well to minimize the presence of suspended cells outside of the intended irradiation depth. The plates were irradiated sequentially, with the cells remaining outside of the medium for less than five minutes per plate. Fresh culture medium was then immediately returned to each well.

Proton irradiations were performed at four LET values, two proximal to the Bragg peak (3.5 and 7.6 keV/µm) and two on the distal edge (14.8 and 15.8 keV/µm) with three primary dose levels (1, 2, and 3 Gy) defined at the 3.5 keV/µm step. We selected these dose levels based on the high radiosensitivity of lymphocytes reported in the literature^28,29^. Due to the experimental geometry, delivered physical doses varied over the LET conditions, ranging from 1 Gy to 4.74 Gy (Table 1). Data for eight donors were evaluated after 48 hours following irradiation with five also evaluated after 24 hours following irradiation. An additional dose level of 0.5 Gy was also evaluated for three donors after 48 hours (Table 1).

**Table 1.**
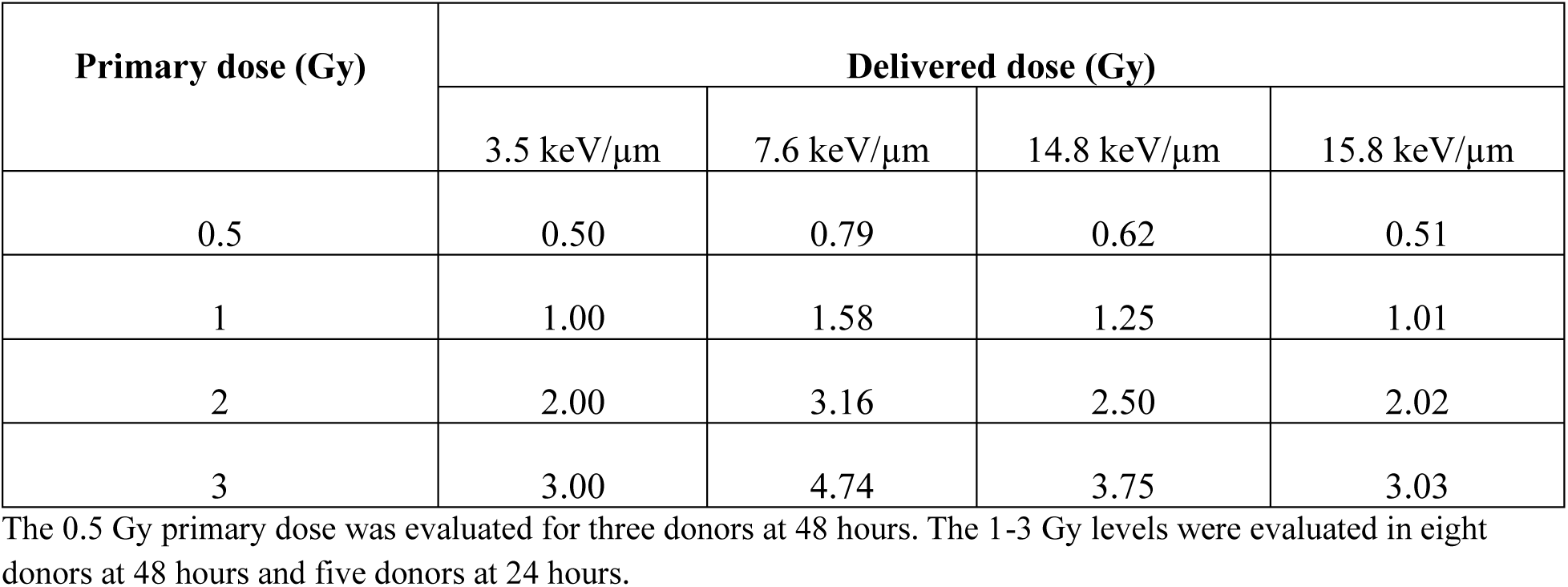
Delivered dose and LET_D_ values for proton irradiation.

PBMCs from a separate group of healthy donors were irradiated using an orthovoltage photon irradiator X-RAD 320 (Precision X-Ray) [320 kVp, 12.5 mA, 2 mm Al filter (half-value layer = 1 mm Cu), source-to-surface distance = 51 cm, 20 cm x 20 cm field]. Photon irradiations were performed for 1, 2, 3, 4, and 5 Gy. All five donors were evaluated at the 24-and 48-hour post-irradiation time points with corresponding unirradiated controls. Cell preparation, culture conditions, and flow cytometric assessment were performed using the same protocol used in the proton irradiations.

### Flow cytometry and viability assessment

At 24 and 48 hours post-irradiation, PBMC viability and apoptosis were evaluated using an Annexin V-FITC Apoptosis Staining/Detection Kit (Abcam, catalog no. ab14085), according to the manufacturer’s instructions. Briefly, cells were collected at the indicated time points, washed with phosphate-buffered saline (PBS), and resuspended in the Annexin V binding buffer. Cells were then stained with Annexin V-FITC and propidium iodide (PI) and incubated according to the manufacturer’s recommended conditions, protected from light. Following staining, samples were acquired by BD LSRFortessa flow cytometer. Data were analyzed using FlowJo software (version 10.10).

Lymphocytes were identified based on their forward and side scatter characteristics. Cell viability and apoptotic status were determined based on Annexin V and PI staining (Figure S2). Four distinct populations were identified: viable cells (Annexin V⁻/PI⁻), early apoptotic cells (Annexin V⁺/PI⁻), late apoptotic cells (Annexin V⁺/PI⁺), and necrotic cells (Annexin V⁻/PI⁺). The proportion of each population was calculated as a percentage of the total lymphocyte population.

### Data processing and normalization

For each donor, irradiation, and time point, measurements from the available technical replicates were averaged to obtain a single donor-level value. Cell viability was defined as the percentage of AnnexinV^-^/PI^-^ cells within the gated lymphocyte population. Mean viability for each irradiation condition was normalized to the mean viability of the corresponding unirradiated control from the same donor and time point:

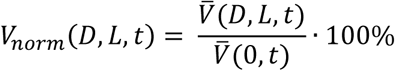

where V_norm_(D,L,t) is the normalized cell viability (%), *V̅*(D,L,t) is the mean fraction of viable cells following irradiation at dose (D), LET_D_ (L), and post-irradiation time point (t), and *V̅*(0,t) is the mean fraction of viable lymphocytes in the coordinating unirradiated controls.

### Statistical analysis

Statistical analysis was performed using MATLAB R2026b. Replicates were averaged within each donor condition, irradiation condition, and time points with individual donors treated as independent biological replicates. Data is presented as mean ± standard error of the mean (SEM) unless otherwise noted. Statistical significance was evaluated using a two-sided threshold of p < 0.05.

Linear mixed effects models with donor-specific random intercepts were used to account for inter-donor variability and the repeat measurements within donors. Models including LET were compared to dose-only models to assess the impact of LET. Apoptotic fractions were expressed as percentage point changes relative to the donor-specific controls. In order to compare dose response between low-LET protons and orthovoltage photons over the 1-3 Gy range, models with and without dose-by-modality were compared. Separate analyses were done for the 24- and 48-hour time points using maximum-likelihood estimation and compared using likelihood ratio tests and the Akaike information criterion (AIC).

Paired comparisons were done to evaluate the differences between time points and low and high LET irradiation conditions (3.5 and 15.8 keV/µm) at approximately matched doses. 95% confidence intervals (CIs) were calculated for the mean paired differences using Student’s t-distribution. Leave-one-donor-out sensitivity analysis was used to assess how robust the LET associated effects are for viability and late apoptosis.

## Results

### Dose- and LET_D_-dependent lymphocyte viability following proton irradiation

Proton irradiation resulted in a dose dependent reduction in lymphocyte viability both 24 and 48 hours following irradiation (Figure 2). After 24 hours, the reduction in viability was relatively small across the investigated dose and LET_D_ conditions. At an LET_D_ of 3.5 keV/µm, the mean control normalized viability decreased from 90.6 ± 2.0% at 1 Gy to 84.2 ± 2.3% at 3 Gy. At an LET of 15.8 keV/µm, the viability decreased from 87.5 ± 1.8% at 1.01 Gy to 83.0 ± 2.2% at 3.03 Gy. After 48 hours, the reduction was more pronounced. At an LET of 3.5 keV/µm, the mean control normalized viability decreased from 79.6 ± 2.8% at 1 Gy to 64.1 ± 5.7% at 3 Gy. At an LET of 15.8 keV/µm, the viability decreased from 73.2 ± 3.1% at 1.01 Gy to 55.5 ± 4.5% at 3.03 Gy. Lower viability was generally observed at higher LET_D_ conditions compared to lower LET_D_ conditions at the 48-hour time point. This suggests that both dose and LET_D_ contribute to the observed reduction in lymphocyte viability, particularly when assessed after 48 hours.

**Figure 2.**
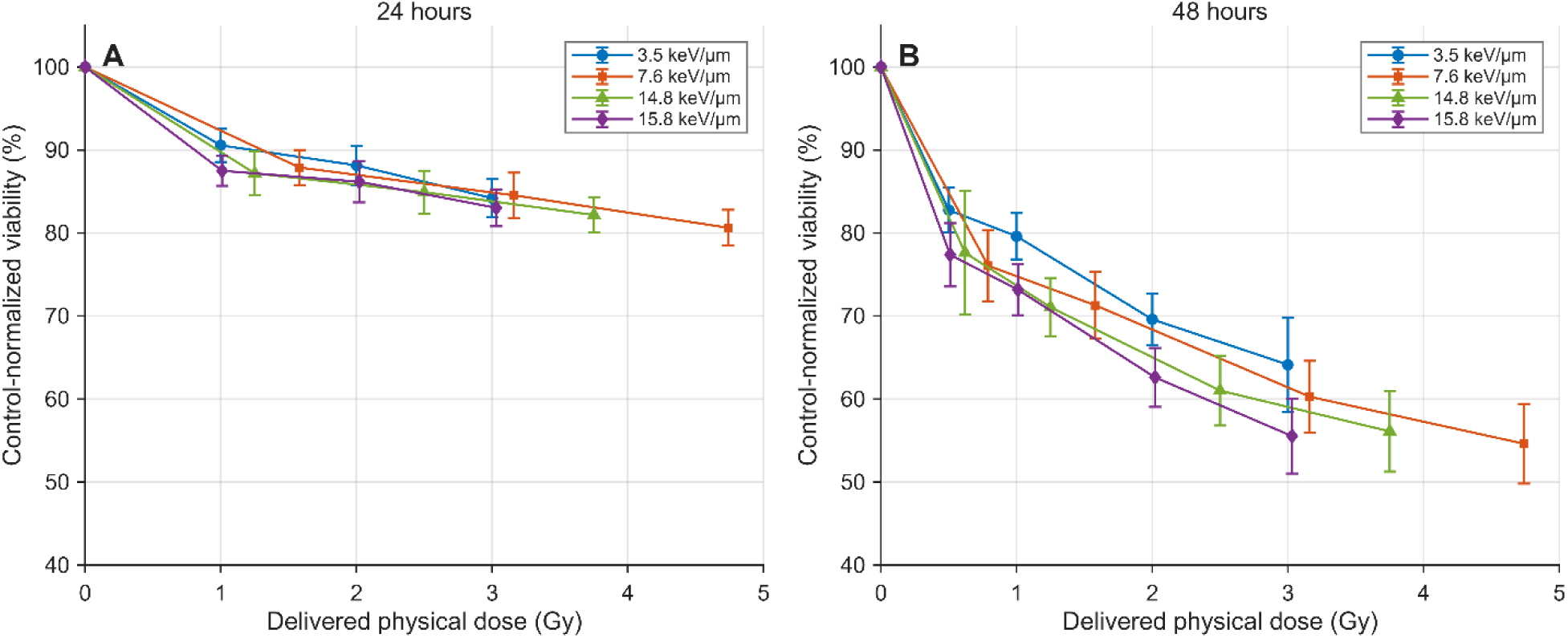
Control-normalized lymphocyte viability reported as a function of dose at (A) 24 hours and (B) 48 hours following proton irradiation at LET values of 3.5, 7.6, 14.8, and 15.8 keV/µm.

Points represent the mean ± standard error of the mean (SEM) across independent donors (n = 5 at 24 hours, n = 8 at 48 hours, except the lowest dose condition where n = 3 at 48 hours). Replicates were averaged within each donor before normalization and calculation of group statistics.

Lymphocyte viability was compared at 24 and 48 hours post-irradiation using paired donors (n = 5) to understand the impact of post-irradiation incubation time (Figure S3). For all dose and LET combinations, control-normalized viability decreased from 24 hours to 48 hours post irradiation. At an LET of 3.5 keV/µm, the mean reduction in viability between 24 and 48 hours was 7.7, 15.8, and 20.2 percentage points for 1, 2, and 3 Gy, respectively. At an LET of 15.8 keV/µm, there was a reduction of 11.5, 21.0, and 25.4 percentage points at doses 1.01, 2.02, and 3.03 Gy, respectively. Overall, the reduction of lymphocyte viability between 24 and 48 hours became more prominent with increasing dose.

In order to evaluate the association between LET and lymphocyte viability while minimizing the differences from dose, lymphocyte viability was compared between proton irradiation at 3.5 and 15.8 keV/µm (“low” and “high” LET, respectively) at approximately matched doses (Figure 3). At the 24-hour time point, higher LET was associated with a modest reduction in viability. The mean paired reductions were 3.1, 2.0, and 1.2 percentage points at approximately 1, 2, and 3 Gy, respectively. At the 48-hour time point, larger differences were observed. The mean paired reductions were 6.4, 7.0, and 8.6 percentage points at approximately 1, 2, and 3 Gy, respectively. Averaging across the three dose levels within each donor yields an overall mean difference between low and high LET of -2.1 percentage points (95% CI: -2.9 to -1.3; n = 5) after 24 hours and -7.3 percentage points (95% CI: -8.5 to -6.2; n = 8) after 48 hours.

**Figure 3.**
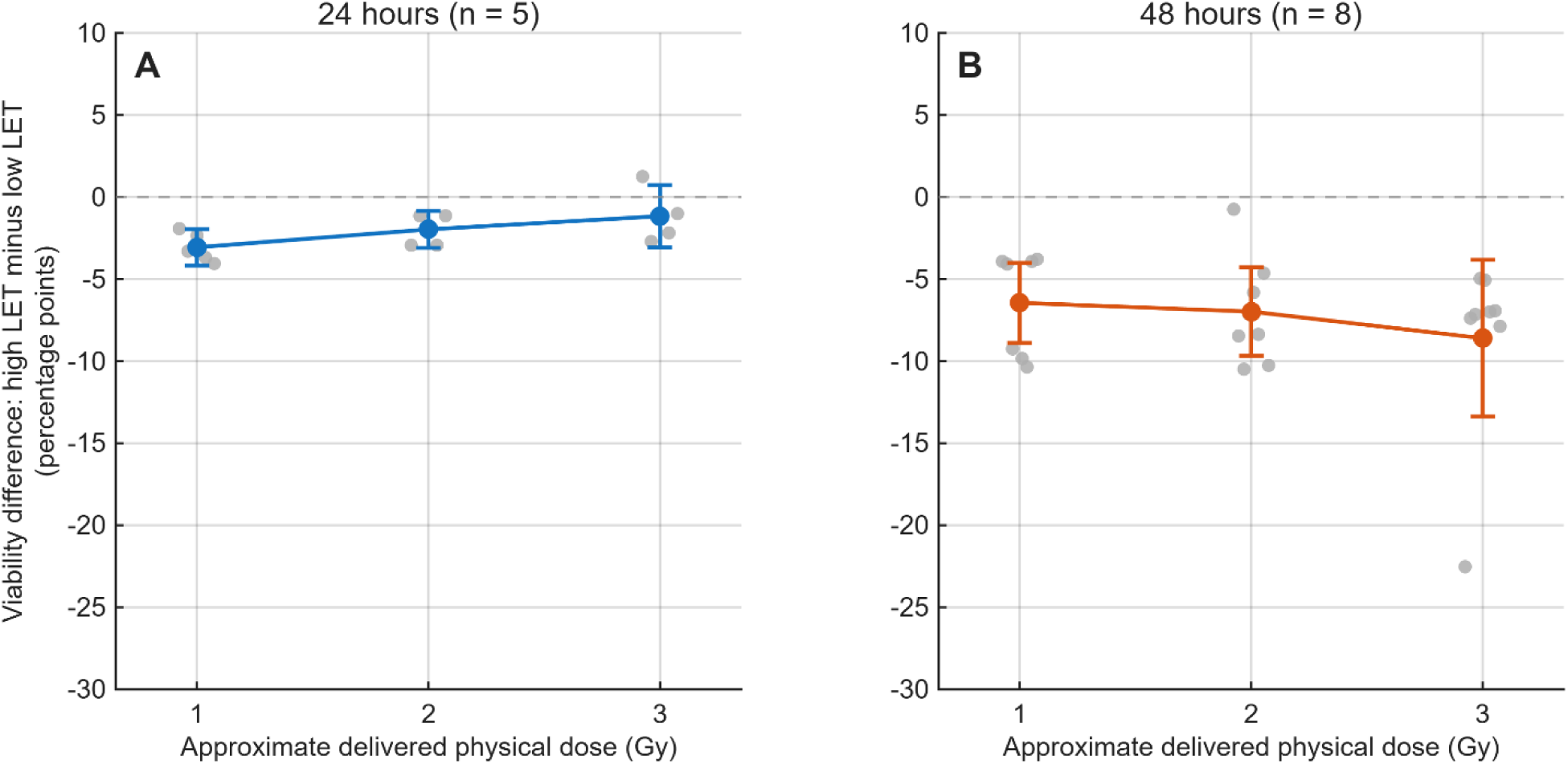
Effect of proton LET on lymphocyte viability at approximately matched physical doses. Paired differences were calculated using control-normalized lymphocyte viability between high LET (15.8 keV/µm) and low LET (3.5 keV/µm) proton irradiation after (A) 24 hours and (B) 48 hours post irradiation. Comparisons were calculated within individual donors at three approximately matched dose levels. Points represent the mean ± 95% CI. The delivered doses were 1.00, 2.00, and 3.00 Gy at 3.5 keV/µm and 1.01, 2.02, and 3.03 Gy at 15.8 keV/µm. Gray points represent the individual donor paired differences and the blue and orange markers indicate the mean ± 95% CI (n = 5 for 24 hours, n = 8 for 48 hours). Negative values are indicative of lower viability at high LET compared to low LET.

Leave-one-donor-out sensitivity analyses were done to assess the robustness of the paired LET comparisons. The mean paired differences remained negative after excluding each donor for both 24 and 48 hours.

Linear mixed effects models were fit separately at each time point to further evaluate the contribution of LET accounting for dose and repeated measurements within donors. Including LET significantly improved model fit compared to dose only models at 24 hours (AIC: 216.06 compared to 240.85; likelihood ratio test p = 2.27×10-7) and 48 hours (AIC: 597.84 compared to 628.43; likelihood ratio test p = 1.14×10-8). Higher LET was associated with reduced lymphocyte viability after adjusting for dose at 24 hours (β = -0.161 percentage points per keV/µm; 95% CI: -0.215 to -0.106) and 48 hours (β = -0.546 percentage points per keV/µm; 95% CI: -0.719 to -0.373) (Figure S4A). Population level and donor specific model predictions at a dose of 2 Gy illustrate this association while accounting for inter-donor variability (Figure S5). This supports an association between increasing LET and reduced lymphocyte viability with a more prominent effect after 48 hours.

To further characterize the reduction of lymphocyte viability, the early- and late-apoptotic populations were analyzed at 24 and 48 hours post irradiation (Figure 4). Early apoptosis had comparatively small changes across the dose and LET conditions for both time points, with no consistent relationship with dose and LET. Conversely, late apoptosis exhibited a clearer dose response. After 24 hours, the mean late apoptotic fraction increased from 6.4% - 9.5% at the lower dose level to 12.2% - 13.7% at the higher dose level, depending on LET. This is more substantially demonstrated after 48 hours, where the mean late apoptotic fraction increased from 15.6% - 20.1% at the lower dose level to 30.9% - 36.4% at the higher dose level, depending on LET. Higher LET tended to be associated with greater incidence of late apoptosis.

**Figure 4.**
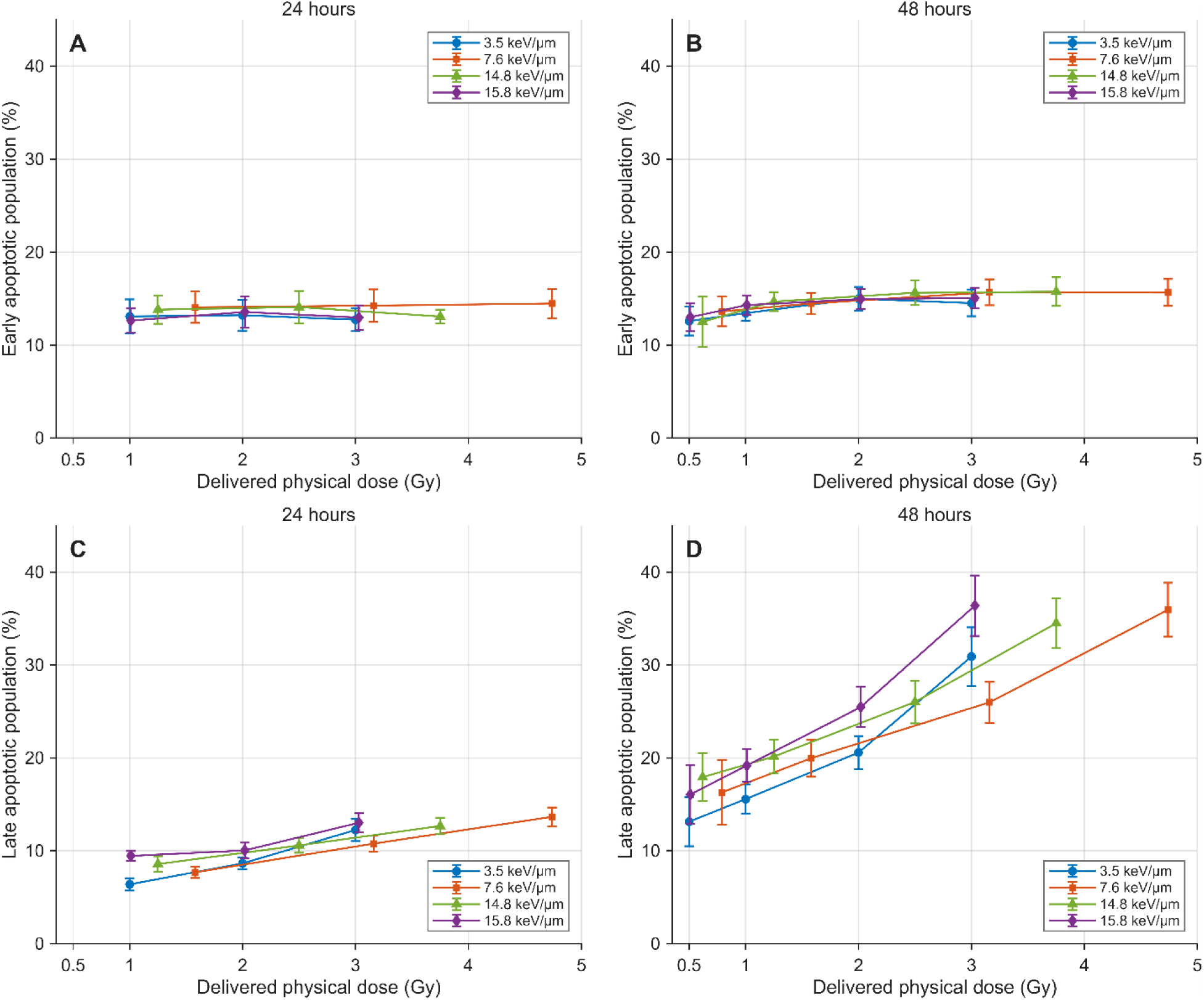
Early and late apoptotic lymphocyte populations as a function of dose and LET. This graph shows the percentages of lymphocytes classified as early apoptotic (AnnexinV+/PI-) at (A) 24 hours and (B) 48 hours as well as late apoptotic (AnnexinV+/PI+) at (C) 24 hours and (D) 48 hours following irradiation. The cells were irradiated at LET values of 3.5, 7.6, 14.8, and 15.8 keV/µm. Data points show the mean ± SEM across independent donors (n = 5 at 24 hours, n = 8 at 48 hours, and n = 3 for the 0.5 Gy values). Replicates were averaged within each donor before calculation of group statistics.

Linear mixed effects models were fit separately at each time point to evaluate the contribution of LET to apoptosis after accounting for dose and repeated measurements within donors (Figure S4B). Apoptotic fractions were expressed as percentage point changes relative to donor-specific unirradiated controls for the mixed effects analysis. LET was not significantly associated with early apoptosis after both 24 and 48 hours. However, increasing LET was significantly associated with increased late apoptosis after 24 hours (β = 0.127 percentage points per keV/µm; 95% CI: 0.069 to 0.185) and 48 hours (β = 0.351 percentage points per keV/µm; 95% CI: 0.213 to 0.489). Including LET significantly improved model fit compared to dose only models at both time points (likelihood ratio test p = 4.96 × 10-5 and p = 2.25 × 10-6, respectively).

Leave-one-donor-out sensitivity analyses were done to assess the robustness of the association between LET and late apoptosis. The LET coefficients remained positive after excluding each donor for both 24 and 48 hours.

In order to provide a reference for the interpretation of lymphocyte sensitivity to proton irradiation, control normalized viability for lymphocytes irradiated with orthovoltage photons were compared after 24 and 48 hours (Figure 5). Photon irradiation resulted in a dose dependent reduction in viability at both time points but was more substantial after 48 hours.

**Figure 5.**
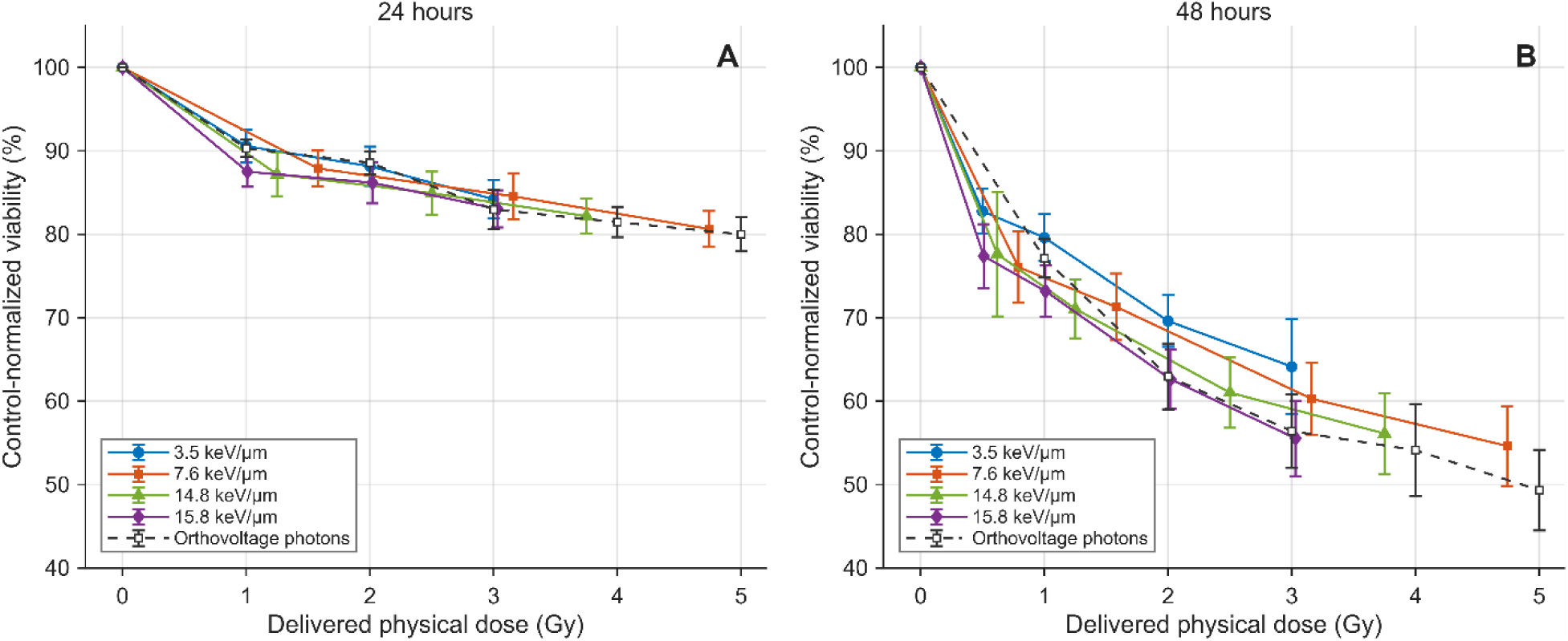
Comparison of lymphocyte viability following proton and photon irradiation, with normalized lymphocyte viability at (A) 24 hours and (B) 48 hours following irradiation. The data is plotted as a function of dose, with unirradiated controls represented as 100% viability at 0 Gy. Data points show the mean ± SEM across independent donors with replicates averaged within each donor. For photon irradiations n = 5 for each time point, and for proton irradiation, n = 5 for 24 hours and n = 8 for 48 hours except at primary dose 0.5 Gy where n = 3. Photon and proton experiments were performed with independent donor groups.

Linear mixed effects models were fit to normalized lymphocyte viability for low LET proton and orthovoltage photons over the 1-3 Gy dose range. After 24 hours, the estimated dose response slopes were -3.67 and -3.18 percentage points per Gy for photons and 3.5 keV/µm protons, respectively. After 48 hours, the estimated slopes were -10.36 and -7.74 percentage points per Gy for photons and 3.5 keV/µm protons, respectively. No statistically significant differences in dose-response slopes were detected at either 24 hours (p = 0.495) or 48 hours (p = 0.232).

## Discussion

In this study, we investigated the impact of proton dose and dose-averaged linear energy transfer (LET_D_) on lymphocyte viability 24 and 48 hours after irradiation. Increasing dose was associated with reduced lymphocyte viability, which was substantially more apparent after 48 hours. Increasing LET_D_ was independently associated with reduced viability after accounting for the impact of dose. This effect was supported by comparisons of approximately matched doses and linear mixed effect analyses. Higher LET was also associated with increased late apoptosis. Comparisons between orthovoltage photons and low LET protons (3.5 keV/µm) did not identify statistically significant differences in the dose-response slopes at both 24 and 48 hours. The findings from this study indicate that proton LET is associated with lymphocyte viability and apoptotic responses, highlighting the potential importance of considering LET_D_ when evaluating the biological effects of proton therapy on lymphocytes.

An important finding of this study was that increasing proton LET was associated with reduced lymphocyte viability, even after accounting for the impact of dose. Comparisons between the lowest (3.5 keV/µm) and highest (15.8 keV/µm) LET at approximately matched physical doses demonstrated consistently lower viability after high LET irradiation. This difference was more pronounced after 48 hours, where the mean reduction of viability from higher LET protons was 7.3 percentage points, compared to a 2.1 percentage point reduction after 24 hours. These observations were supported by linear mixed effects analyses for all LET conditions that identified a negative association between LET and viability after adjusting for dose. Leave-one-donor-out sensitivity analyses demonstrated that one donor did not drive the observed differences. These results provide experimental support that proton LET contributes to reduced lymphocyte viability beyond the impact of dose alone. This is consistent with the broader understanding that the biological effectiveness of protons can vary with LET, especially in regions of high LET such as near the distal edge of the proton range.

Substantially greater lymphocyte viability reductions were found after 48 hours compared to after 24 hours for all of the assessed dose and LET combinations. This finding was supported by paired comparisons within the same donors and suggests that the biological effects of radiation continue to evolve post-irradiation. Analysis of the apoptotic populations provided further insight into this response. Early apoptotic populations exhibited relatively small changes over the included dose and LET conditions. Late apoptotic populations increased with dose at both time points and was more pronounced after 48 hours. Mixed-effects analyses identified a positive association between LET and late apoptosis after accounting for dose, which is consistent with the LET-dependent reductions in lymphocyte viability. These findings suggest that increased apoptosis may contribute to the greater reduction in viable lymphocytes at 48 hours, particularly following higher LET irradiation. However, since the apoptosis was assessed at two discrete times, the progression of cells cannot be directly evaluated.

Comparison of lymphocyte viability following irradiation with orthovoltage photons and low LET protons (3.5 keV/µm) showed no statistically significant differences in dose response slopes at both 24 and 48 hours. It is notable also that orthovoltage photons generally produce lower-energy secondary electrons than conventional megavoltage photon beams utilized in clinical radiation therapy, which can result in differences between radiation quality and biological effectiveness. For example, the LET_D_ of 200 kVp x-rays has been reported to be approximately 3.5 keV/µm^30^. It is plausible that the RBE of orthovoltage photons used may be similar to that of low LET protons. Therefore, the photon irradiation conditions used in this study may not fully represent conventional clinical photon irradiation. Although these findings do not establish a biological equivalence between the two radiation modalities, they provide a useful reference for interpreting the effects of increasing LET within the proton conditions.

The observed reduction in lymphocyte viability with increasing proton LET may have implications for understanding radiation induced lymphopenia (RIL), which has been associated with adverse clinical outcomes in multiple cancer populations. Although proton therapy can reduce the integral dose delivered to normal tissues compared to photon therapy, the spatial distribution of LET introduces another consideration when evaluating biological effects. Elevated LET near the distal edge of the beam and laterally scattered low energy protons may increase the biological impact of radiation delivered to regions containing lymphocytes or other components of the immune system. These findings suggest that dose alone may not fully characterize the potential impact of proton radiation on lymphocytes, providing a rationale for investigating LET-dependent lymphocyte response in future RIL risk models and treatment planning approaches. However, the extent to which these findings extend to clinically observed lymphopenia has not yet been established.

Interestingly, the dose-response relationships observed in this study suggest lower apparent radiosensitivity compared with some previous reports^28,29^. However, there is substantial variability in experimentally measured lymphocyte radiosensitivity reported in literature^13^. Falcke et al. found relatively small reductions in T-cell viability at doses below 2 Gy after 24 hours with greater reductions at later time points, which is consistent with the time-dependent response in this study^31^. Additionally, lower radiosensitivity has been reported in other studies using apoptosis-based analysis endpoints^32^. Differences in biological endpoints, experimental conditions, lymphocyte subpopulation composition, and intrinsic differences in donor sensitivity may contribute to this variability. Nakamura et al., whose findings are frequently cited when describing high lymphocyte radiosensitivity, used clonogenic survival as the endpoint instead of cell viability^28^. Lymphocytes categorized as viable based on Annexin V and PI staining may still have impaired proliferative ability or function.

When interpreting these findings, there are several limitations to consider. First, there was a relatively small number of donors, particularly for the 24 hour analysis which limits the precision and generalizability of the findings. Additionally, the delivered dose varied across LET conditions, so the effects of dose and LET could not be completely separated experimentally. However, this was addressed through approximately dose-matched comparisons and statistical analysis. Viability and apoptosis were assessed only at the 24 and 48 hour time points, limiting the characterization of the temporal evolution of radiation-induced cell death. The photon and proton experiments also utilized independent donor groups, which may introduce additional biological variability when assessing the modality differences. Further, in these experiments we have utilized isolated PBMCs in in vitro conditions, which cannot reproduce the complicated biological environment and dynamic irradiation patterns experienced by circulating lymphocytes during clinical radiation therapy. Therefore, further investigation is required to determine how the observed LET dependent effects relate to lymphocyte depletion in patients treated with proton therapy. Finally, in this study, lymphocytes were identified based on forward scatter (FSC-A) and side scatter (SSC-A) characteristics without the use of specific cell-surface markers. Therefore, we could not distinguish between T cells (CD3⁺), NK cells, and B cells (CD19⁺) or determine which lymphocyte subsets were most susceptible to LET-induced effects. Future studies incorporating additional lineage-specific markers are recommended to characterize the differential effects of LET exposure on distinct lymphocyte populations and provide a more comprehensive understanding of lymphocyte radiosensitivity.

Additional studies incorporating larger donor cohorts, a broader range of dose and LET combinations, and additional post-irradiation time points would help further characterize the impact of dose and LET on lymphocyte viability. The development of quantitative models describing lymphocyte response as a function of dose and LET may provide a foundation for incorporating these effects into existing models of RIL risk. These approaches could ultimately inform the evaluation of proton treatment plans for RIL risk and the development of strategies to reduce this immune suppression. These findings demonstrate an association between increasing proton LET and reduced lymphocyte viability, which supports the further investigation of LET as a potentially important factor in the biological effects of proton therapy on circulating lymphocytes.

## Conclusions

In this study, increasing proton LET was associated with reduced lymphocyte viability after accounting for dose. This effect was more pronounced 48 hours following irradiation than 24 hours following irradiation. Higher LET was also associated with increased late apoptosis, suggesting apoptotic cell death may contribute to the reduction in viability. These findings highlight the importance of considering LET when evaluating the biological effect of protons on lymphocytes and provide a foundation for future studies incorporating LET-dependent lymphocyte responses into RIL risk prediction and treatment planning.

## Conflict of Interest Statement

M.E.G. reports grant support from the National Institutes of Health and Sigma Xi for the submitted work. S.H.L. reports grant support from Beyond Spring Pharmaceuticals and Nektar Therapeutics, participation on advisory boards for Beyond Spring Pharmaceuticals and Creatv Microtech, and co-founding of Seek Diagnostics and ONE2N Therapeutics, all outside of the submitted work. R.M. reports grant support from the National Institutes of Health outside of the submitted work. All other authors declare no conflicts of interest.

## Funding Statement

This research is supported by the National Heart, Lung and Blood Institute of the National Institutes of Health under award number 5F31HL176043-02. The content is solely the responsibility of the authors and does not necessarily represent the official views of the National Institutes of Health. Funding was also provided by a Sigma Xi Grant in Aid of Research. The South Campus Flow Cytometry Core is supported by Cancer Center Support Grant NCI# P30 CA16672.

