## Supplement for "Effects of Proton Dose and Linear Energy Transfer on Human Peripheral Blood Lymphocyte Viability"

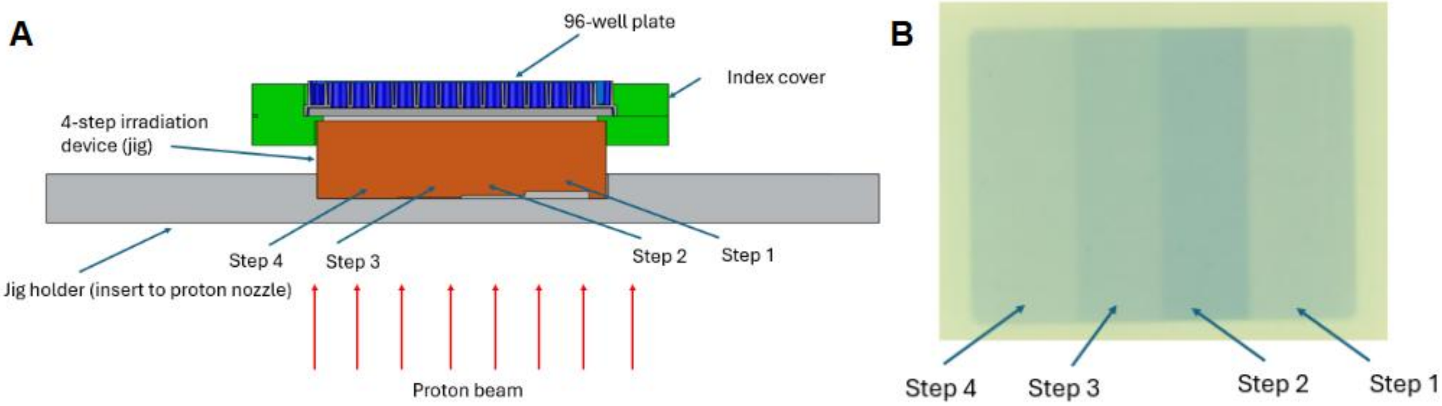


**Figure S1.** Jig design and validation. (A) Schematic of the four-step Lucite irradiation device (“jig”), showing the positioning of the 96 well plate relative to the beam. (B) Representative scan of the Gafchromic EBT4 film used to qualitatively verify dose uniformity.

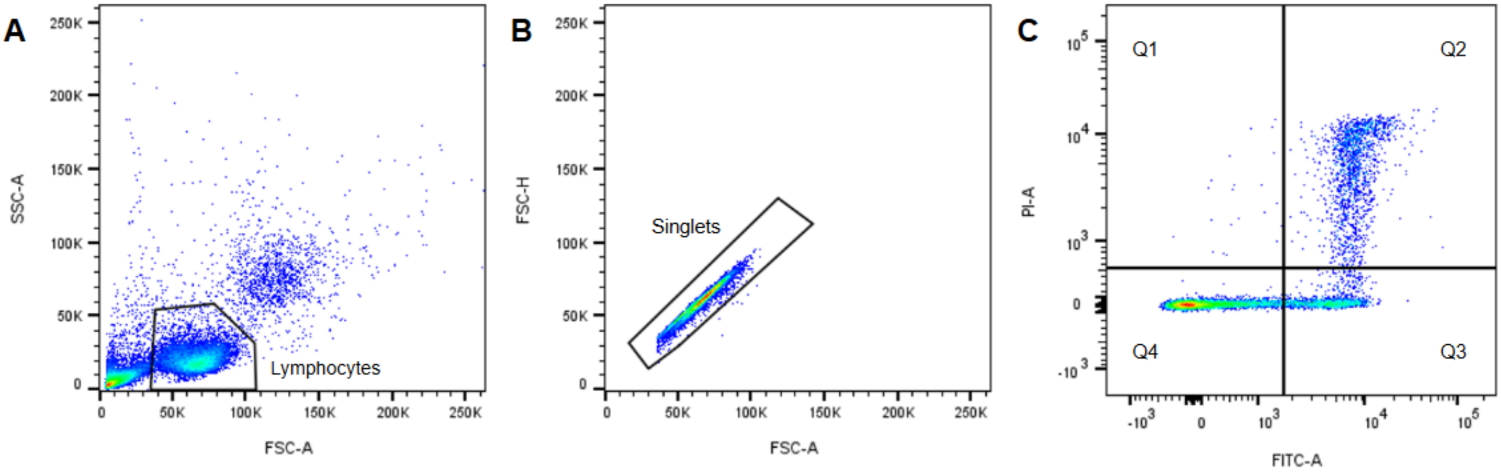


**Figure S2.** Representative flow cytometry gating strategy for assessment of lymphocyte viability and apoptosis. (A) Lymphocytes were identified based on forward scatter area (FSC-A) and sides scatter area (FSS-A) characteristics. (B) Singlets were selected based on FSC-A and forward scatter height (FSC-H). (C) Lymphocytes were classified based on Annexin V and propidium iodide (PI) staining into four populations: necrotic (Q1, Annexin $V^-/PI^+$), late apoptotic (Q2, Annexin $V^+/PI^+$), early apoptotic (Q3, Annexin $V^+/PI^-$), and viable (Q4, Annexin $V^-/PI^-$).

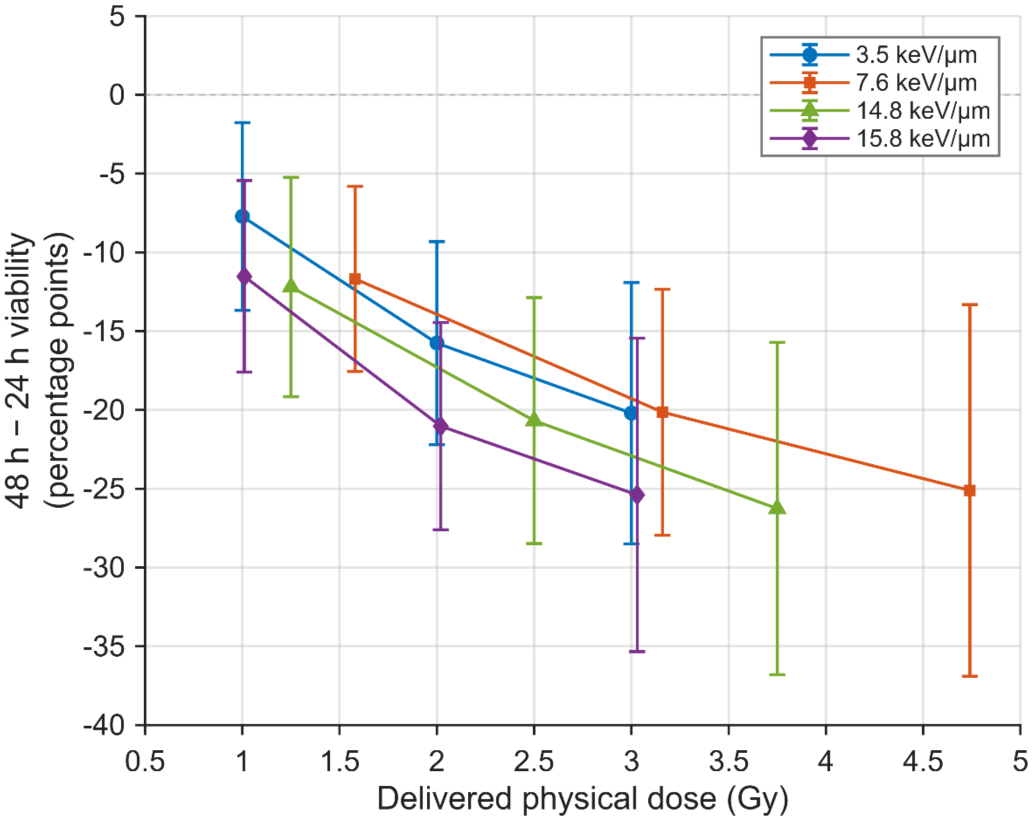


**Figure S3.** Paired comparison of lymphocyte viability between 24 and 48 hours post-irradiation. The change in control-normalized lymphocyte viability was calculated as viability at 24 hours subtracted from viability at 48 hours in percentage points. Calculations were done with pairs of five independent donors. Points represent the mean paired difference ± 95% CI across donors (n=5). Negative values are indicative of lower viability at the 48-hour time point compared to the 24-hour time point.

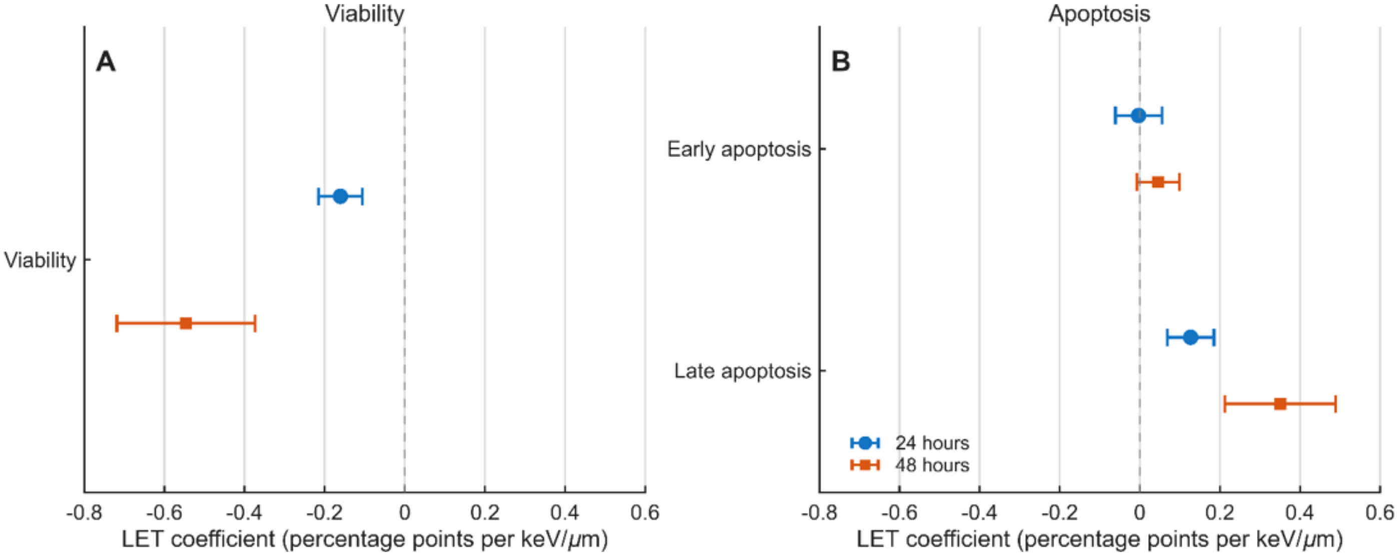


**Figure S4.** LET coefficients from linear mixed effects models for (A) control-normalized lymphocyte viability and (B) early and late apoptosis after 24 and 48 hours following irradiation. Models used delivered dose and LET as fixed effects and donor-specific random intercepts. Points represent the estimated LET coefficients with 95% confidence intervals ($n = 5$ at 24 hours and $n = 8$ at 48 hours). Coefficients represent the estimated percentage-point change in each endpoint per unit LET increase after accounting for dose.

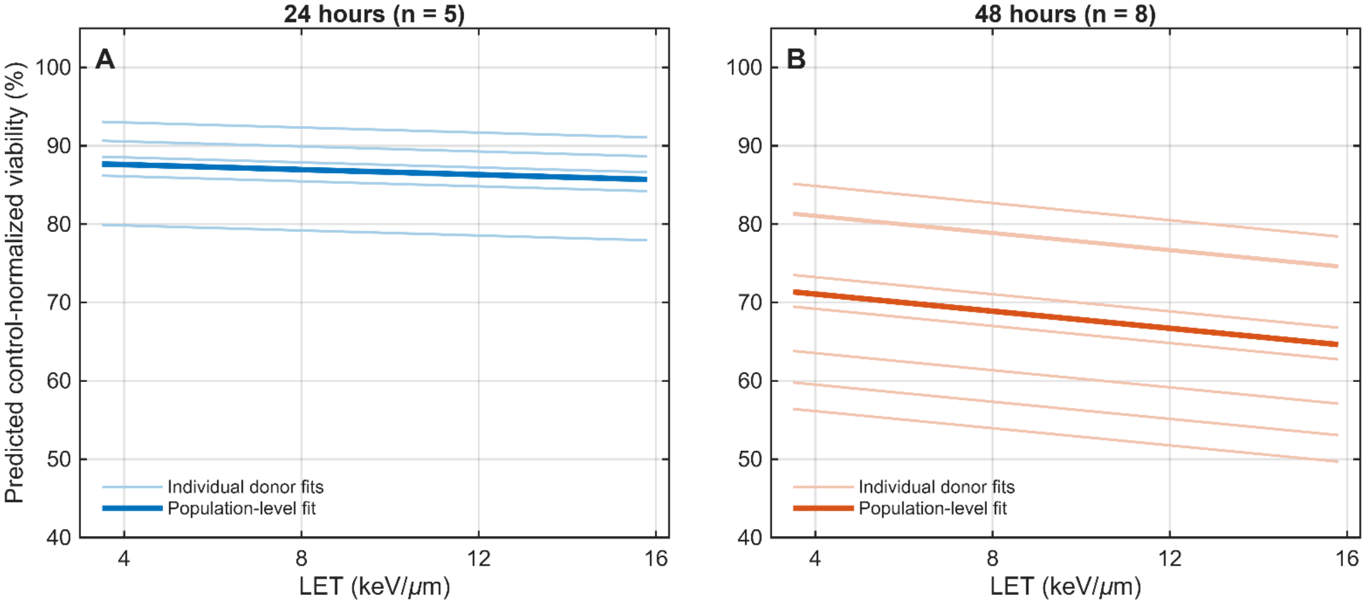



**Figure S5.** Linear mixed effects model predictions of control-normalized lymphocyte viability as a function of LET at a dose of 2 Gy, (A) 24 hours and (B) 48 hours following irradiation. Faint lines represent the donor-specific predictions and bold lines represent population-level predictions (n = 5 at 24 hours and n = 8 at 48 hours). The parallel donor specific lines reflect the variability in the fitted intercepts with a common LET coefficient at each time point. All lines represent model predictions, not directly measured viability.
